# Treefrog calling behavior driven by mutual-assessment of their own and rival body size

**DOI:** 10.64898/2026.11.30.770164

**Authors:** Guilherme Augusto-Alves, Camille Desjonquères, Luís Felipe Toledo, Cinthia Aguirre Brasileiro

## Abstract

In anurans, the advertisement call is primarily associated with reproduction, as males use it to attract mates. It also plays a key role in regulating intrasexual interactions. Through this call, males can assess the physical characteristics of neighboring males, maintain spacing between males, and mediate aggressive interactions. Here, we tested whether the Brazilian treefrog *Boana albomarginata* males alter their calling behavior in response to simulated intruders differing in advertisement call frequency or duration through a playback experiment. We hypothesized that males would adjust their responses based on their own size and their perception of the rivals’ size. Additionally, we tested whether variation in spectral and temporal call properties elicits different behavioral responses during male-male interaction. We found that males of *B. albomarginata* increased their call rate, call response rate, and emission of territorial calls during conspecific call stimuli compared with the noise control. However, response intensity was greater when males were exposed to the longer-duration call stimulus and was positively related to focal male body size, indicating that responses incorporate information about both rivals’ characteristics and the focal male own condition. Furthermore, increases in call rate were not random, but males temporally adjusted their calls to the stimulus, forming an antiphonal calling pattern. This study provides evidence for the role of spectral and temporal properties in male-male interactions in *B. albomarginata* and highlights graded territorial responses consistent with mutual assessment of the body size, and presumably the competitive potential, of both the focal male and the perceived rival.

## Introduction

Acoustic properties of signals mediate social interactions across animal taxa by encoding information about emitter that are relevant in both intersexual and intrasexual interactions and often used by receivers to assess their morphological and physiological traits. For instance, body size is often inferred by other individuals from spectral properties (Davies and Halliday 1978; Bee et al. 1999; Linhart and Fuchs 2015), as there is typically a negative relationship between body size and signal frequency, a pattern known as acoustic allometry (Connaughton et al. 2000; Garcia et al. 2017; Tonini et al. 2020; Augusto-Alves et al. 2021; Friis et al. 2021; Escalona et al. 2025; Choi 2026). Temporal parameters also can directly be associated with male condition and/or size, or indirectly (e.g. birds territorial size and foraging capacity) although they also depend on temperature as well (Gottlander 1987; Fischer et al. 2004; Castellano and Rosso 2006; Pettitt et al. 2012; Augusto-Alves et al. 2024). Therefore, both spectral and temporal signal parameters commonly mediate social interactions (Gerhardt et al. 2000; Gerhardt and Huber 2002; Protti-Sánchez et al. 2023).

In anurans, the advertisement call stands out as the most conspicuous and frequently emitted signal, especially during the breeding season (Toledo et al. 2015; Köhler et al. 2017). Primarily associated with reproduction, males use this call to attract potential mates, providing females with critical information, such as their reproductive maturity, spatial location, body size, and physical condition (Ryan 1980; Forester and Czarnowsky 1985; Gerhardt 1991), and thereby yielding information that females can use to make their mating decisions (Höbel et al. 2022). Simultaneously, the advertisement call has a secondary function, playing a key role in male–male interactions by enabling the assessment of rivals’ physical traits, maintaining spacing between males in the chorus, and mediating territorial defense and other intrasexual agonistic behaviors (Wilczynski and Brenowitz 1988; Rose and Brenowitz 1991; Gerhardt and Bee 2007; Wells and Schwartz 2007; Chuang et al. 2017).

Associations between call properties and male traits are frequently documented through recordings obtained in natural environments combined with morphological measurements (e.g., Pettitt et al. 2012; Velez and Guajardo 2021; Forti et al. 2022). This approach elucidates the direction of which information is encoded in call properties, but it does not indicate how these properties are decoded in each context. In this sense, playback experiments can provide more precise insights into the functions of each call property in intraspecific interactions, since manipulating the calls allows control over each tested property (e.g., Bee et al. 2000; Reichert and Gerhardt 2014; Stratman et al. 2021; James et al. 2022; Andreani et al. 2023). For example, in an experiment with *Lithobates clamitans* in which calls were broadcast at different frequency ranges, males decreased the frequency of their own advertisement calls in response to low-frequency stimuli, therefore, the frequency of an opponent’s call elicits modifications in calling behavior, indicating that males use dominant frequency to assess opponent traits and respond accordingly during aggressive encounters (Bee et al. 1999). In another study, playbacks using natural calls with modified temporal properties showed that focal males of *Diasporus diastema* adjust their call timing based on the call interval configurations contained in the presented stimulus (Capshaw et al. 2020). Both studies described here, like many others in the literature (Arak 1983; Wells and Schwartz 1984; Protti-Sánchez et al. 2023), demonstrate that spectral and temporal properties of calls play important roles in mediating male-male interactions in anurans.

The Brazilian treefrog *Boana albomarginata* is an Atlantic rainforest endemic species, with a broad distribution in the Brazilian coastal region (Carnaval et al. 2009; Frost 2026). Over the past two decades, research on social communication within this species has increased substantially. Both reproductive and agonistic interactions have been documented and described, showing that its social interactions are mediated by different call types, including advertisement and territorial calls, and visual displays (Hartmann et al. 2005; Giasson and Haddad 2006; Giasson and Haddad 2007; Furtado and Nomura 2014). Furthermore, associations between the spectral and temporal properties of males’ advertisement calls and their body size and body condition have been documented across populations (Rebouças et al. 2020; Augusto-Alves et al. 2024 respectively). These multipopulational studies indicate that call frequency and duration cand convey information about body size and condition, although the relationships vary among populations. Such association have also been reported for Bertioga, the population sampled in the present study (Augusto-Alves et al. 2024)

Despite this growing body of evidence, it remains unclear whether males actively use these acoustic cues to assess rivals during agonistic encounters, and whether their responses depend on their own body size. In this study, we tested whether *B. albomarginata* males display plastic changes in their calling behavior in response to the simulated arrival of an intruder male at their calling site, and whether their response to variation in the intruder’s call properties depends on their own body size. For this, we broadcast calls with spectral and temporal properties below, above and at the population mean. Based on previously documented associations between call properties and male traits, we hypothesized that males would adjust their territorial response according to both their own body size and traits of the intruder inferred from its calls, as predicted by mutual-assessment models, in which contestants base their decisions on their own traits relative to those of their rival. We predicted that larger males would increase their calling effort (call rate, call response rate, and emission of territorial calls) in response to all conspecific call stimuli, while smaller males would decrease their calling and would respond territorially only to acoustic stimuli that represent smaller males. Lastly, by independently manipulating the spectral and temporal properties of the advertisement call, we aimed to evaluate whether variation in these acoustic properties elicits different behavioral responses, thereby assessing their respective roles in male-male interactions.

## Materials and Methods

### Study site and data sampling

We conducted this study in a private campsite area, in the municipality of Bertioga (23°49’06”S, 46°05’08”W), state of São Paulo, Brazil. We carried out the experiment with 28 *Boana albomarginata* males during three field expeditions (05-08 November; 17-19 November; and 11-14 December 2024). Individuals originated from three ponds within the same area (∼5,200 m²). We tested only sexually mature males, identified by their calling activity prior to the experiment.

### Preparation of the acoustic stimuli

We chose to test the dominant frequency and call duration properties, as these properties have high biological importance in anurans acoustic interaction (e.g., Gerhardt et al. 2000; Zhu et al. 2016; Bernardy et al. 2024). To prepare the acoustic stimuli, we quantified the natural variation in advertisement call properties from 30 males recorded in the same population. These recordings were obtained from a previous study, and are available at the Fonoteca Neotropical Jacques Vielliard (FNJV), Museu de Diversidade Biológica (MDBio), Universidade Estadual de Campinas (Unicamp) (FNJV: 43831–58; 43860–1). In that study, each of the 30 males were recorded approximately for three minutes with digital recordings (ZOOM H4n PRO and Marantz PMD 661 MKII digital with their built-in microphones). Recordings were made approximately 1 m away from the calling individual (Augusto-Alves et al. 2024). *Boana albomarginata* males emit advertisement calls as single calls or as call series composed of two or more calls, (see Fig. S1 of Augusto-Alves et al. 2024). Within a call bout, males often alternate between single calls and call series. To reflect this natural variation, all stimuli included both single calls and call series. For calculating average values, we used only single calls to determine the averages for single call, and only the calls from calls series to determine the averages for call series. The mean ± SD properties of single call were: call duration = 0.154 ± 0.021 s; intercall interval = 3.52 ± 1.548 s; dominant frequency at the beginning of the call = 2.34 ± 0.124 kHz; dominant frequency at the end of the call = 2.56 ± 0.078 kHz. While the mean ± SD properties of call series were: call duration = 0.148 ± 0.026 s; intercall interval = 0.298 ± 0.047 s; dominant frequency at the beginning of the call = 2.38 ± 0.093 kHz; dominant frequency at the end of the call = 2.5 ± 0.089 kHz. Acoustic measurements were conducted at Raven PRO 1.6.5 (K. Lisa Yang Center for Conservation Bioacoustics, 2025) and followed metrics from previously study with the species (see Fig. S1 of Augusto-Alves et al. 2024). To calculate the mean and standard deviation, outlier values identified using the boxplot procedure were excluded. The complete set of spectral and temporal properties of all analyzed males is available in Zenodo repository (doi.org/10.5281/zenodo.21493591).

Based on these values, we generated five different call stimuli: (1) one with the mean dominant frequency and duration of the advertisement call (abbreviated as MP for Mean Properties); (2) one with decreased call duration (-D); (3) one with increased call duration (+D); (4) one with decreased dominant frequency (-F); and (5) one with increased dominant frequency (+F). The decreases and increases in call properties were set to the mean ± 2 standard deviations, following the approach used by Bosch et al. (2000). To build each stimulus, we selected natural calls from the 30 initially analyzed males that had similar dominant frequency traits, and we edited the call duration by increasing (pasting additional pulses) or decreasing (deleting pulses) the number of pulses composing each call, using the software Audacity (Audacity Team 2025). Files used to select calls are available at the Fonoteca Neotropical Jacques Vielliard (FNJV), under the following voucher number: FNJV 43832 (single call) and FNJV 43833 (call series) for MP, +D, and -D; FNJV 43853 for +F (both single call and call series); and FNJV 43860 (single call) and FNJV 43856 (call series) for -F. Additionally, as a control stimulus, we generated a synthetic white noise (abbreviated as WNC for “White Noise Control” throughout the manuscript) with the same duration as the call and within the species’ call frequency range (300–3200 Hz). This noise was constructed with the ‘*seewave*’ package (Sueur et al. 2008) in R version 3.6.3 (R Core Team 2019). All stimuli were three minute-long. For the call stimuli, we repeated the single call followed by the intercall interval and a call group composed of six calls (the mean number of calls composing a call series found for males from the same locality). For the control, we repeated the noise using the same intercall interval duration. All stimuli were saved in .wav format. All spectral and temporal values of the constructed stimulus are detailed in Table S1, and the representative spectrograms are shown in Figure 1.

**Figure 1.**
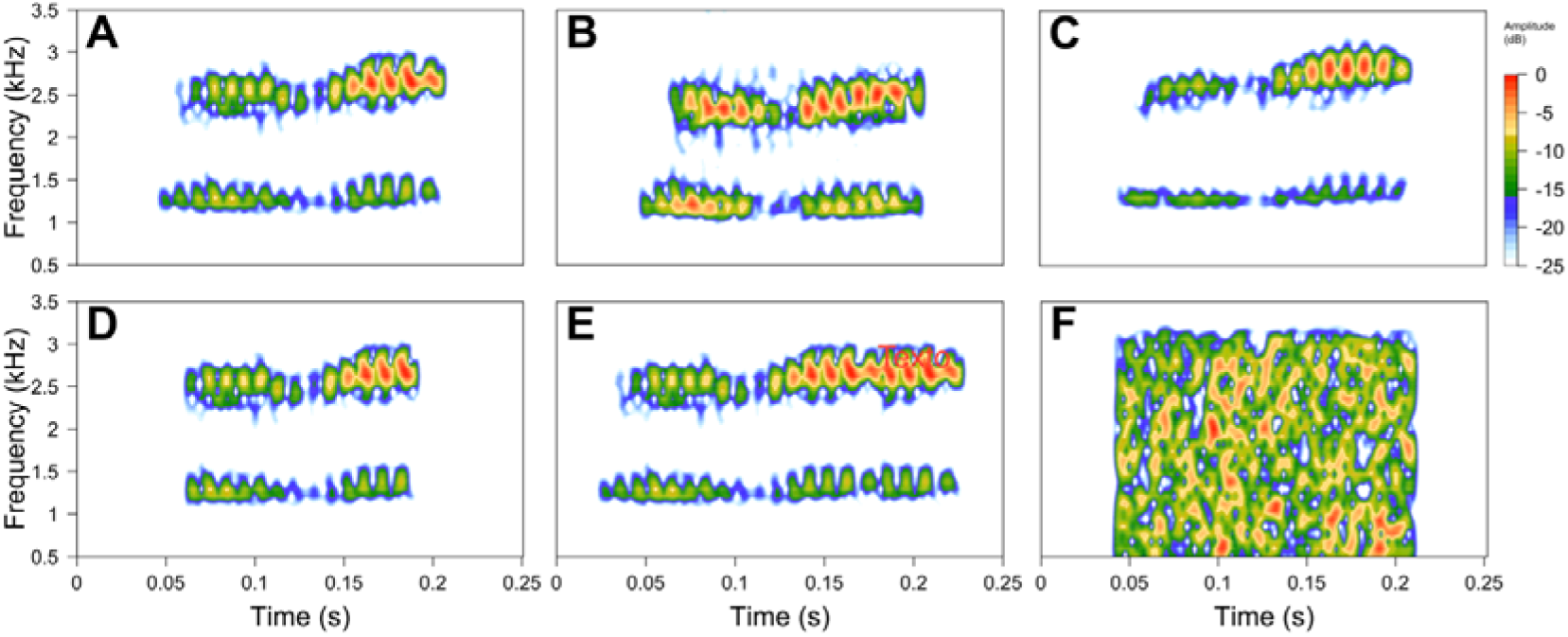
Spetrogram of the *Boana albomarginata* calls used to construct the acoustic stimuli. A) call with the mean advertisement call properties (MP; available at the Fonoteca Neotropical Jacques Vielliard (FNJV 43833)); B) call with decreased dominant frequency (-F; FNJV 43856); C) call with increased dominant frequency (+F; FNJV 43853); D) call with decreased call duration (-D; FNJV 43833); E) call with increased call duration (+D; FNJV 43833); F) white noise control (WNC). Spectrograms constructed in the ‘*seewave*’ package with the following parameters: window size = 512, overlap = 90%.

### Experimental design

The experiment was performed in the field. After finding the focal male, we positioned a tripod in front of it. Attached to this tripod, we included a speaker (JBL Go 2 Bluetooth), positioned 0.90 m above the ground, to broadcast the acoustic stimuli; a digital recorder (Tascam DR-05XP with its built-in microphones; sampling rate of 44.1 kHz, and resolution of 16 bits) to record the vocal response of the male; and a red light lamp to allow visual monitoring of the male without altering its calling behavior. The tripod was positioned such that the speaker was one meter away from the focal male (measured with a laser distance measurer Instruthern), standardizing stimulus amplitude and minimizing variation in perceived signal strength across trials.

We presented all six acoustic stimuli to each tested male, following a within-subject experimental design. Initially, we recorded the call of the male without broadcasting any stimulus for three minutes. After that, the stimuli were broadcast for three minutes each, followed by a three-minute silent interval between them, resulting in a total experimental duration of 36 min per male. Recordings with male response were saved in .wav format. The order of stimulus presentation was randomized among individuals, for that, we previously arranged six different orders of stimuli and prepared the recordings in advance (Table S2). One of these six options was randomly selected for each individual in the field. All acoustic stimuli were presented at a sound pressure level of 85 dB, measured one meter away from the speaker, ensuring standardized signal intensity across trials. Before experiments, the sound level meter was calibrated at 1 kHz at 94 and 114 dB. All sampled males were chosen to be calling either alone or with other males located at a distance greater than three meters. This approach minimized acoustic interference from conspecifics and ensured that the broadcast stimuli exerted the greatest influence on the focal male’s calling behavior.

After the end of the experiment, males were captured for measuring their snout–vent length (SVL; digital caliper with 0.1 mm precision). During each night of sampling individuals were placed in a plastic collect bag (20 x 30 cm), while we sampled other individuals. Lastly, individuals were toe-clipped to avoid testing the same individual, and all were released at their original calling sites at the end of sampling each night. Holding time varied from a few minutes (for the last individuals sampled) to approximately 3 hours (for the first individuals sampled at night), as all releases occurred at the end of the sampling period.

### Audio analyses

The analyses were carried out in Raven PRO 1.6.5 (K. Lisa Yang Center for Conservation Bioacoustics, 2025), using the spectrogram view with 60% contrast, 60% brightness, and 512 DFT. In *B. albomarginata*, the dominant frequency is generally located in the second visible harmonic band; however, in some exceptions, it can appear in the first visible band (Augusto-Alves et al., 2024). For this reason, we selected only the second visible harmonic band to standardize the process across all males. We measured seven call properties: call duration; call rate (number of calls emitted per minute); intercall interval; peak frequency within the second visible harmonic band (peak frequency function in Raven); frequency 5% within this band (frequency 5% function in Raven); frequency 95% within this band (frequency 95% function in Raven); and call response rate (Figure S1 of Augusto-Alves et al. (2024) demonstrates how all acoustic measurements were taken, except for the call response rate, which is explained next). The response call rate quantifies the number of calls emitted shortly after a stimulus call. Call response rate was calculated as the total number of calls emitted by the tested male immediately following the stimulus calls, divided by the number of stimulus calls presented during the recording, and multiplied by 100 (reported as a percentage). Responses were visually assessed in the spectrogram view during call analyses, and Figure 2 shows a visual example of how the response rate was determined.

**Figure 2.**
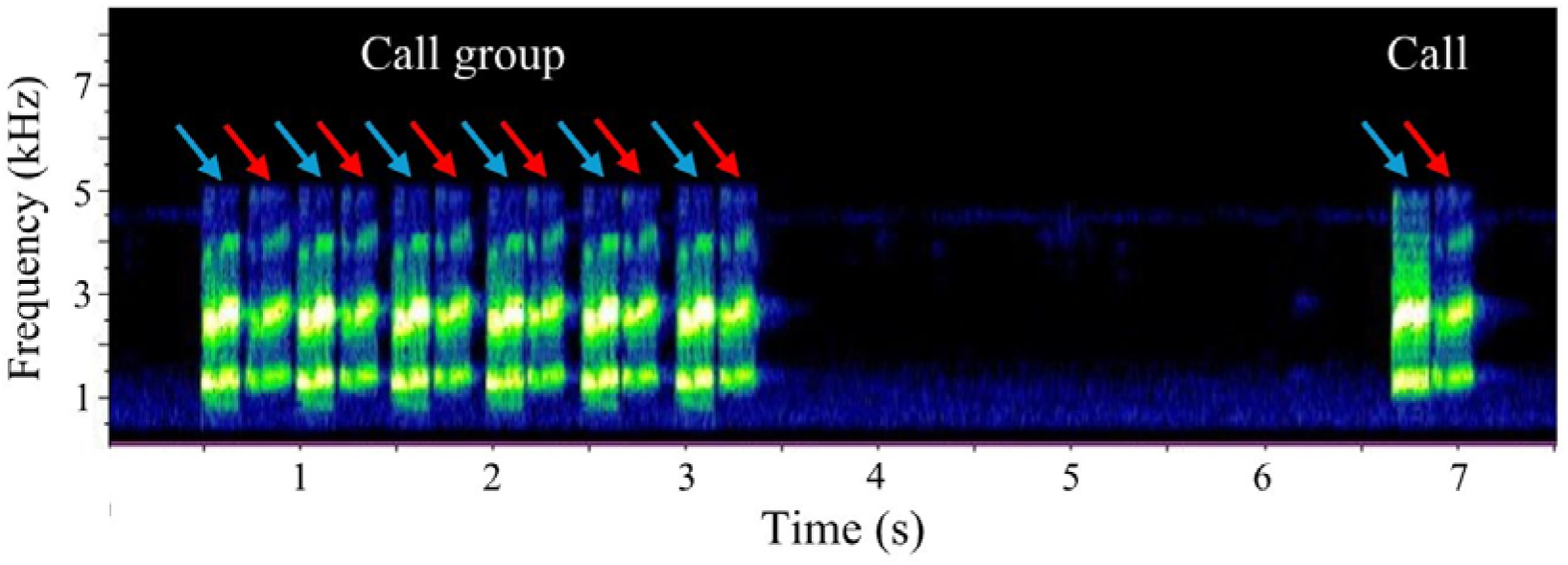
Example of response call rate metric. The response call rate quantifies the number of calls emitted shortly after a stimulus call. It was calculated as the total number of calls emitted by the tested male immediately following the stimulus calls, divided by the number of stimulus calls presented during the recording. In this illustration, the stimulus calls are indicated by blue arrows, while the responses of the tested male are indicated by red arrows. In this case, since the male responded to all broadcasted calls, the response call rate is 100%. Note that the male responded both when the calls were emitted in groups and when they were emitted individually.

To examine the effect of the playback stimuli on male calling behavior, we evaluated dominant frequency within the second visible harmonic band, 90% bandwidth, call duration, call rate, call response rate, and number of territorial calls. Except for call response rate, these variables were also measured during the pre-stimulus period to provide baseline values. We did not include the minimum (frequency 5%) and maximum (frequency 95%) frequencies as response variables because of their high collinearity with dominant frequency (*|r|* > 0.7). Although call rate and call response rate are collinear, we decided to evaluate both variables in separate models because they address different behavioral aspects. Call rate determines whether the number of calls per minutes increases with the treatments, whereas call response rate quantifies the occurrence of calls following stimulus calls according to the response criterium described above. All these properties were measured in the pre-stimulus period (before any sound stimulation), and during the call stimuli and noise control stimulus. We did not temperature-correct call properties, as all experimental treatments were conducted within a short time window (36 min) and under similar temperature conditions, with an overall mean ± SD: 21.24 ± 1.32 °C. Raw dataset produced by this study is available in Zenodo repository (doi.org/10.5281/zenodo.21493591).

### Statistical analyses

We ran one generalized linear mixed model (GLMM) for each of the five call properties (dominant frequency, 90% frequency bandwidth, call duration, call rate, and call response rate) as the response variable, including an interaction between experiment treatment (pre-stimuli or one of the six acoustic stimuli) and individuals body size (SVL) as a fixed factor and individual identity as a random effect. For these models, we used a Gaussian distribution with an identity link function. For number of territorial calls, as discrete variable, we ran a GLMM using a Poisson distribution with a log link function, with same structure, interaction between experiment treatment and SVL as fixed factor and the individual identity as a random factor.

We assessed the assumptions of normally distributed and homogeneous residuals by visually examining Q–Q plots and plots of residuals versus fitted values, with both indicating no deviation from the assumptions. Model stability was assessed by refitting the model while removing one level of the random effects at a time and checking whether the range of fixed-effect estimates included zero, which would indicate unstable estimates. This procedure revealed instability in some estimates, and this was taken into account when interpreting the model results (Table S3). The significance of the models terms were assessed using analysis of variance (ANOVA). Following a significant ANOVA, post hoc pairwise comparisons were conducted. To infer the differences in call properties among experiment periods (pre-stimuli or acoustics stimuli), we used the Estimated Marginal Means (function *‘emmeans’*), while to assess the effects of the interaction between stimuli and male SVL on these properties, we used Estimated Marginal Trends (*‘emtrends’* function), both in the ‘*emmeans*’ package. *P*-values were adjusted for multiple comparisons using Tukey’s method. Models were run using the functions ‘*lmer*’ and ‘*glmer*’ from the package ‘lme4’ (Bates et al. 2015), in R version 4.5.1 (R Core Team, 2025).

### Ethical note

All experimental procedures complied with current Brazilian legislation. Experiments were approved by the Instituto Chico Mendes de Conservação da Biodiversidade (#91643-2), Instituto de Pesquisas Ambientais (#61824/2024), the Ethics Committee on Animal Use of the Federal (#3933260324), and registered at the Sistema Nacional de Gestão do Patrimônio Genético e do Conhecimento Tradicional Associado (#AF88708).

The playback experiment consisted of 3 minutes of playback stimulation always followed by 3 minutes of rest, totaling 18 minutes of playback and 18 minutes of rest. Body size measurements were conducted quickly, taking no more than one minute of handling per individual. Toe clipping is a common and widely accepted method for marking frogs, particularly in species that do not present individualized color patterns that allow photoidentification, as is the case for our focal species. No frogs were removed from the wild after the experiments were completed, and all individuals were released at their original calling sites at the end of the same night’s sampling. While waiting for the end of sampling, males were kept individually in plastic bags containing water from the original pond to avoid dehydration. These procedures were adopted to maintain the highest possible standards of animal welfare during the study. The use of animals in this study adheres to the ASAB/ABS Guidelines for the Use of Animals in Research (ASAB Ethical Committee/ABS Animal Care Committee 2026). This same ethical conduct was applied in this study as well as in the previous study from which we obtained the recordings used to produce the call stimuli (Augusto-Alves et al. 2024).

## Results

Our results demonstrate that the broadcast acoustic stimuli affected male call rate (*X*²_6_ = 73.3, *P* < 0.001; Figure 3A). Post hoc comparisons revealed that all call stimuli elicited higher call rates than the white noise control (WNC; all *P* < 0.001). In addition, call rate was higher during the MP and +D stimuli than during the pre-stimulus period (*P* = 0.012 and *P* < 0.001, respectively; see Table S4 for *P*-values of comparisons among all stimuli). Male body size was positively related to call rate, and the interaction between stimulus treatment and male body size was significant (SVL: *X*²_1_ = 4.32, *P* = 0.038; Figure S1; interaction: *X*²_6_ = 13.86, *P* = 0.031; Figure 4). However, pairwise comparisons of the slopes relating SVL to call rate detected no significant differences between treatments (all *P* > 0.05; Table S5). Despite this, the estimated slopes describing the relationship between SVL and call rate were numerically steeper for all five call stimuli than for the Pre and the WNC, which showed relatively flat relationships (Figure 4).

**Figure 3.**
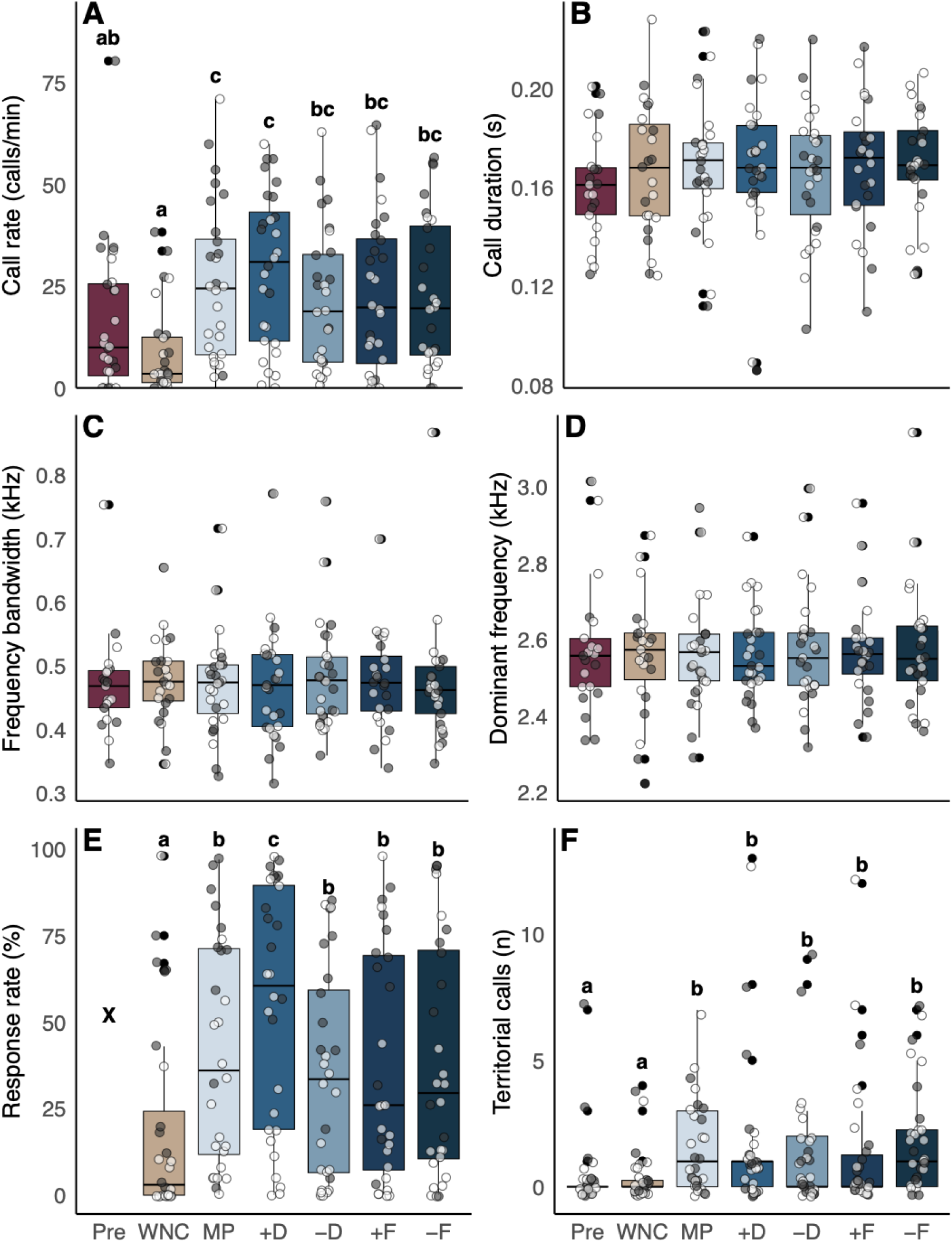
*Boana albomarginata* advertisement call properties during the pre-stimuli period and under the influence of different acoustic stimuli. A) call rate; B) call duration (s); C) frequency bandwidth (kHz); D) dominant frequency (kHz); E) response rate; and F) number of emitted territorial calls emitted. In all graphics, gray dots represent observed values from males larger than the population mean body size, whereas white dots represent values from males smaller than the population mean (calculated based on the males used to produce the call stimuli); outliers are highlighted in black dots. Boxplots indicate median, upper, and lower quartiles, upper and lower whiskers enclose the data range. When present, lowercase letters indicate significantly different groups (*P* < 0.05). Abbreviations for the treatments: Pre = pre-stimuli; WNC = white noise control; MP = call constructed with the mean of advertisement call properties; +D = acoustic stimulus constructed by increasing the call duration; -D = acoustic stimulus constructed by decreasing the call duration; +F = acoustic stimulus constructed by increasing the dominant frequency; -F = acoustic stimulus constructed by decreasing the dominant frequency. The color code used in this figure matches that of the other figures in this study; shades of blue indicate acoustic stimuli based on real *B. albomarginata* calls, in relation to the pre-stimuli period (in dark red) and the noise control (in beige).

**Figure 4.**
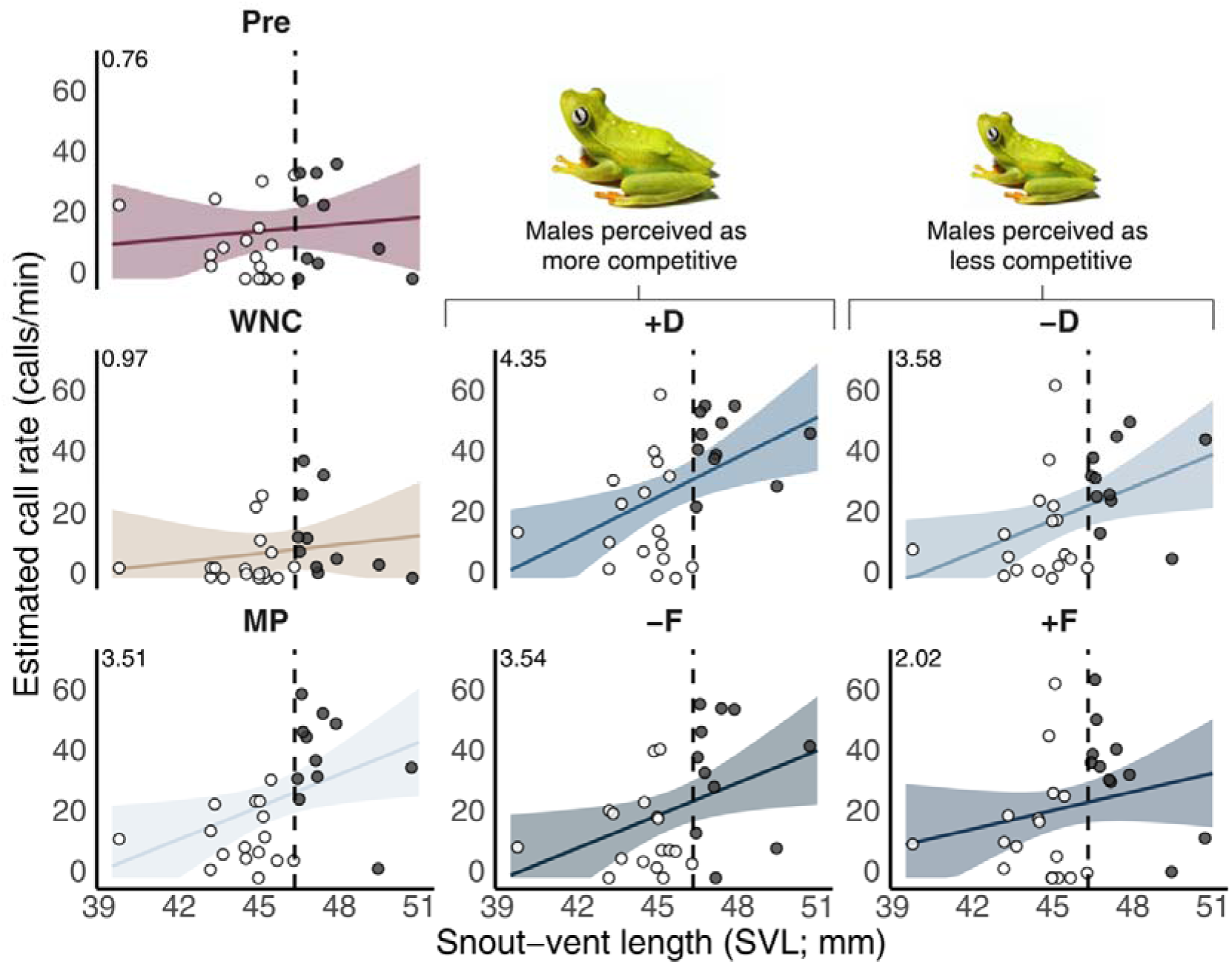
Interaction between *Boana albomarginata* advertisement call rate and snout-vent length (SVL) during the pre-stimuli period and under the influence of different acoustic stimuli. In all graphics, gray dots represent observed values from males larger than the population mean body size, whereas white dots represent values from males smaller than the population mean (calculated based on the males used to produce the call stimuli). Dashed line represents the population average size (46.34 mm of SVL). The fitted line represents the estimates, with the shaded areas indicating the 95% CI of the model estimates. Values top left of each panel indicate the slope of increase in call rate for each one-millimeter increment of SVL. Abbreviations of the treatments: Pre = pre-stimuli; WNC = white noise control; MP = call constructed with the mean of advertisement call properties; +D = acoustic stimulus constructed by increasing the call duration; -D = acoustic stimulus constructed by decreasing the call duration; +F = acoustic stimulus constructed by increasing the dominant frequency; -F = acoustic stimulus constructed by decreasing the dominant frequency. As indicated by the frog image insertion, +D and -F stimuli represent larger males, and the -D and +F stimuli represent smaller males. The color code used in this figure matches that of the other figures in this study; shades of blue indicate acoustic stimuli based on real *B. albomarginata* calls, in relation to the pre-stimuli period (in dark red) and the noise control (in beige). Photograph provided by Thaynara Machado.

No effects of the stimuli, SVL, or their interaction were detected when evaluating call duration (Table 1; Figure 3B) and frequency bandwidth (Table 1; Figure 3C).

**Table 1.**
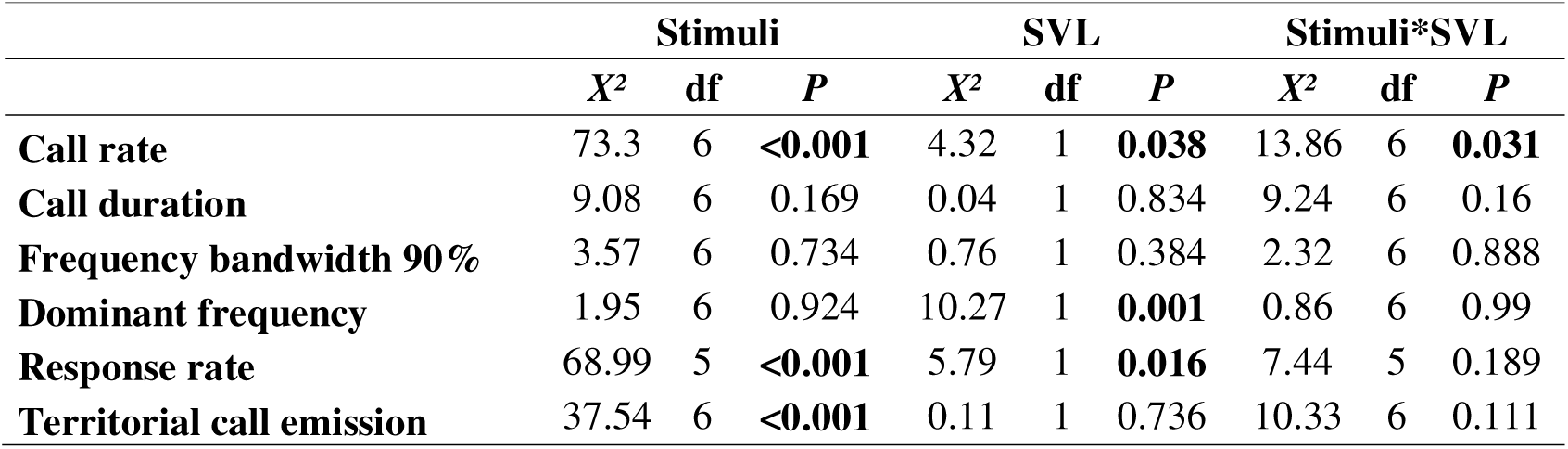
ANOVA results from the linear mixed-effects model (GLMM) showing the effects of acoustic stimuli, male body size (snout-vent length - SVL), and their interaction on the *Boana albomarginata* advertisement call properties. Significant effects are indicated in bold.

|  | **Stimuli** |  |  | **SVL** |  |  | **Stimuli\*SVL** |  |  |
|  | ***X<sup>2</sup>*** | **df** | ***P*** | ***X<sup>2</sup>*** | **df** | ***P*** | ***X<sup>2</sup>*** | **df** | ***P*** |
|---|---|---|---|---|---|---|---|---|---|
| **Call rate** | 73.3 | 6 | **<0.001** | 4.32 | 1 | **0.038** | 13.86 | 6 | **0.031** |
| **Call duration** | 9.08 | 6 | 0.169 | 0.04 | 1 | 0.834 | 9.24 | 6 | 0.16 |
| **Frequency bandwidth 90%** | 3.57 | 6 | 0.734 | 0.76 | 1 | 0.384 | 2.32 | 6 | 0.888 |
| **Dominant frequency** | 1.95 | 6 | 0.924 | 10.27 | 1 | **0.001** | 0.86 | 6 | 0.99 |
| **Response rate** | 68.99 | 5 | **<0.001** | 5.79 | 1 | **0.016** | 7.44 | 5 | 0.189 |
| **Territorial call emission** | 37.54 | 6 | **<0.001** | 0.11 | 1 | 0.736 | 10.33 | 6 | 0.111 |

Male body size was associated with dominant frequency (Table 1; Figure S2), whereas no effects of stimulus treatment or the interaction between SVL and treatment were detected (Table 1; Figure 3D).

Call response rate was affected by the acoustic stimulus presented (*X*²_5_ = 68.99, *P* < 0.001; Figure 3E). Post hoc pairwise comparisons showed that all call stimuli elicited higher call response rates compared to WNC (all *P* < 0.001). Furthermore, males exhibited a higher call response rate to the +D stimulus compared to all other treatments (*P* ≤ 0.034; Table S6). Additionally, call response rate was positively related to male body size (*X*²_1_ = 5.79, *P* = 0.016; Figure S3). The interaction between stimulus treatment and male body size was not significant (Table 1)

Lastly, the number of recorded territorial calls was affected by the broadcast stimuli (*X*²_6_ = 37.54, *P* < 0.001). Post hoc comparisons revealed that all call stimuli resulted in higher territorial calls emission compared to both Pre and WNC (*P* ≤ 0.009 and *P* ≤ 0.01, respectively; Table S7).

## Discussion

We conducted a set of playback experiments on vocally active *Boana albomarginata* males to test whether the simulated approach of an intruder with different body size altered their calling behavior and the relative response based on their own body size. In general terms, we observed that males respond to the simulated nearby male by increasing their advertisement call rate, response rate, and emission of territorial calls independently of the calls stimuli broadcasted, but with greater magnitude towards the longer-call duration stimulus.

Previous studies have reported relationships between body size or condition and both spectral (negative relationship), and temporal (positive relationship) call properties in this species (Rebouças et al. 2020; Augusto-Alves et al. 2024; but see exceptions in islands populations: Rebouças et al. 2020). These relationships suggest that call properties could provide males with information about their rivals. The stronger response to the longer-duration stimulus is consistent with males responding more intensely to calls associated with greater body size or better condition. Males may perceive these calls as signaling greater competitive potential, although we did not experimentally test whether larger males are more likely to win physical contests in *B. albomarginata*. However, contrary to our initial expectations, this response was only partial, as males responded similarly to both intruders with lower- and higher-frequency stimuli.

As with our focal species, the relationships between call properties and body traits are commonly measured in anurans (e.g., *Lithobates clamitans:* Bee et al. 1999; *Oophaga pumilio:* Meuche et al. 2012; *Boana goiana:* Morais et al. 2016). However, to evaluate whether conspecific males actively considered rivals’ body traits during interactions, playback experiments are necessary. In general, males may assess the rival’s competitive status/fighting ability through call properties, as indicated by differences in calling behavior in response to highly competitive stimuli compared with low-competitive stimuli. For instance, *O. pumilio* males decrease their aggressive acoustic response when exposed to stimuli with higher call rates and increase it in response to lower call-rate stimuli (Protti-Sánchez et al. 2023). In another example, *L. clamitans* males lower the pitch of their advertisement calls in response to low frequency stimuli (Bee et al. 1999). In contrast, in other species, no differences in calling behavior are observed when responses to different call types are evaluated. This pattern is observed in the congeneric species *B. goiana*, in which males alter their calling behavior in response to stimuli simulating the arrival of an intruder by decreasing advertisement call rate and increasing territorial call emission; however, this response is independent of whether the stimulus call has a low or high dominant frequency (Morais et al. 2016). We found a similar pattern in *B. albomarginata* for frequency treatments, but a different change in calling activity: males increased advertisement call rate relative to the noise control.

Male body size was positively associated with call and response rates. This agrees with our expectation that larger males would show a greater calling effort (see the color distinction between smaller and larger males than the population mean body size in Figures 3AE and 4). The concept of ‘resource holding potential’ (RHP: Parker 1974) predicts an individual’s capacity to win an interaction if it escalates into a physical contest. Accordingly, the self-assessment and mutual-assessment models discuss cases in which males adjust their territorial responses based on their own RHP or on both the rival’s and their own RHP, respectively (Reichert 2014; Bee et al. 2016). The stronger response to longer calls, together with the association between male size and calling effort, suggests that both the receiver’s traits and the rival’s acoustic signals contribute to the response. This pattern is compatible with mutual assessment, as discussed for other frog species (Garcia et al. 2019; Muñoz et al. 2025). Although uncommon, behavioral observations indicated that the acoustic male-male interaction may occasionally escalate into physical combats in *B. albomarginata* (Giasson and Haddad 2006; GA-A pers. obs.), which can be energetically costly and can result in injuries to one or both males (Martins et al. 1998; Candaten et al. 2020). Therefore, the fact that most male-male interactions in this species are resolved through acoustic signals (but see the use of visual displays and cues in *B. albomarginata*: Hartmann et al. 2005; Giasson and Haddad 2006; Augusto-Alves et al. 2024), reinforces the importance of the call traits as cues mediating agonistic interactions before escalation to physical combat.

The increase in call rate observed in response to call stimuli, in comparison with the control and pre-experiment periods, was not temporally random. Males tended to respond in a synchronized manner with the stimulus, a patter consistent with in antiphonal calling (call response rate: Figures 2 and 3E). *Boana albomarginata* males gather to form choruses (Giasson and Haddad 2006; 2007), which can range from a few individuals to large aggregations (GA-A pers. obs.), and during chorus formation, males commonly call in antiphony with nearby conspecifics (Giasson and Haddad 2006; Giasson and Haddad 2007). Calling in antiphony may carry many advantages for males in chorus. It contributes to reducing interference between the males’ calls (Forester and Harrison 1987). Furthermore, multiple-choice trial studies have shown that females tend to be more attracted to duets or clustered calling stimuli than to males calling alone (Forester and Harrison 1987; Legett et al. 2021; Stratman et al. 2021), and that more females visit the chorus when the chorus is larger (Wollerman and Wiley 2002). Based on this background, and on the fact that the call response rate was higher in response to the longer duration stimulus, we propose two non-mutually exclusive hypotheses to explain this behavior in *B. albomarginata*: (1) calling in antiphony with a rival’s call may increase the territorial response, thereby increasing the probability of preventing the rival from entering or remaining at the calling site; and (2) calling in antiphony may increase the attractiveness of the acoustic interaction and, consequently, the likelihood of a female approaching the chorus. However, these hypotheses remain speculative and require targeted experimental testing.

Changes in the dominant frequency and call duration of advertisement calls in response to close social interactions (simulated through playback experiments) are common and well documented among anurans (Bee et al. 2000; Burmeister et al. 2002; Owen and Gordon 2005; Tárano and Fuenmayor 2014; Höbel 2015; Foratto et al. 2021). These changes from baseline values during rivals’ approach could represent a dishonest outcome aimed at bluffing body size (Bee et al. 2000; Wilson and Angilletta Jr 2015; Deng et al. 2025). However, alternative hypotheses discussing the adaptive reasons for this behavior are still being raised. For example, the magnitude of the decrease in call frequency might contain honest information about males’ RHP. Nevertheless, changes in dominant frequency and call duration were not observed in our focal species. Thus, based on our findings, we suggest that, under the conditions tested, dominant frequency and call duration function as stable and reliable acoustic cues that can be assessed by rivals during male–male interactions in *B. albomarginata*, rather than as dynamically adjusted signals.

Furthermore, by comparing the acoustic responses obtained with stimuli generated with longer- and shorter-call durations, and lower- and higher-dominant frequencies, with the stimulus generated with the mean of these properties, we noticed a greater response (higher call and response rates) to the longer-duration call stimulus and a lower response to the shorter-duration call stimulus. In contrast, no consistent differences were detected in responses to stimuli differing in dominant frequency. Taken together, these findings suggest that, in *Boana albomarginata*, call duration might be a primary acoustic parameter mediating male–male interactions, whereas dominant frequency plays a secondary role.

The call stimuli were constructed using the mean ± 2 standard deviations (SD) of the natural variation in advertisement call properties. We chose this approach because it has been used successfully in previous studies with other anuran species (see Bosch et al. 2000). The higher call response rate elicited by the longer-duration stimulus indicates that this manipulation was sufficient to produce differential responses to call duration in *B. albomarginata.* Moreover, the range of variation generated by this approach is close to the range of variation observed in male calls (see Figure 3B for call duration and Figure 3D for dominant frequency). In addition, the body size of the tested males ranged from 39.8 to 50.7 mm (mean ± SD = 45.6 ± 2.1 mm), whereas that of the males used to estimate natural variation in advertisement calls ranged from 42.1 to 52.0 mm (mean ± SD = 46.3 ± 2.5 mm). The two samples therefore showed similar mean body sizes and substantially overlapping size ranges.

Lastly, one limitation of our study concerns the number of emitter individuals used generate the acoustic stimuli. Although the spectral and temporal properties were defined based on advertisement calls from 30 males thus representing population-level variation, we used only two calls in each stimulus (from two males, one for the single call and one for the group of calls, except for the +F stimulus, for which we used one male). We acknowledge that by using natural calls, uncontrolled features related to individual emitters might have been incorporated. To address this potential bias, several replicate stimuli are usually constructed with calls from different emitter males or synthetic calls might be used. Importantly, MP, +D, and -D were constructed from the same source calls, reducing differences associated with emitter identity among duration treatments. The frequency treatments, however, used calls from different emitters, so responses to these stimuli should be interpreted with this constraint in mind. The consistent differences between conspecific call stimuli and the noise control support our general finding that males adjust their calling behavior to simulated intruders, while additional stimulus exemplars would strengthen comparisons among acoustic treatments.

## Conclusion

Here, we demonstrated that *Boana albomarginata* males plastically increase call rate, call response rate, and the emission of territorial calls as a territorial response to all males that arrive at the calling site, regardless of the simulated intruders’ competitive status (stimuli simulating smaller and larger males). In addition, the magnitude of the response was greater for the longer-call stimulus, and both call rate and call response rate were positively associated with resident body size. Together, these findings suggest that male–male acoustic interactions reflect both the rival’s call properties and the resident’s own traits, a pattern compatible with mutual assessment. We also showed that the increase in call rate is not random. Instead, its timing is adjusted to match the stimulus in an antiphonal pattern. Lastly, the stronger response to the longer-duration stimulus, together with the absence of detectable differences between frequency treatments, highlights the importance of call duration in mediating agonistic interactions under the conditions tested.

## Acknowledgments

We thank Aluízio Durço, Andres Santiago Carrasco-Medina, Mariana Retuci Pontes, Kerolen Cavanholi, and Wilson Oliveira for assistance in the fieldwork. Kerolen Cavanholi for helping with the illustrations. We thank Roger Mundry, who wrote the code ‘glmm.model.stab’ used to assess model stability. We thank Thaynara Machado for providing a photograph of *Boana albomarginata* used in Figure 4. We also thank the staff of the Parque Estadual Serra do Mar – Núcleo Bertioga and of the Camping Clube do Brasil – Bertioga unit for assistance and logistical support during the data sampling.

## Author contributions

Guilherme Augusto-Alves, Cinthia Aguirre Brasileiro, and L. Felipe Toledo designed the study. Guilherme Augusto-Alves conducted the experiment. Guilherme Augusto-Alves analyzed the data with Camille Desjonquères’ supervision. Guilherme Augusto-Alves drafted the manuscript with Camille Desjonquères, Cinthia Aguirre Brasileiro and L. Felipe Toledo providing critical revisions. All authors revised and approved the final manuscript version.

Our study brings together authors from two countries, Brazil and France. Most of the scientists (GA-A, LFT, and CAB) are native to and based in Brazil, where the study was conducted. During the course of the research, GA-A was a visiting postdoctoral researcher based in France, where CD contributed important analyses and discussions related to this research project. Whenever relevant, literature published by scientists from the region was cited.

## Funding

This work was funded by São Paulo Research Foundation (FAPESP #2020/12866-6, #2022/11096-8, #2023/10166-5, #2024/21920-5), and the National Council for Scientific and Technological Development (CNPq #302834/2020-6).

## Conflict of interest statement

The authors declare no conflicts of interest.

## Data availability statement

The analyses reported in this article can be reproduced using the data stored in the Zenodo repository (doi.org/10.5281/zenodo.21493591).

## Notes

### Competing Interest Statement

The authors have declared no competing interest.

